# A nuclear-cytoplasmic compartment model of the cell cycle with two coupled bistable switches

**DOI:** 10.64898/2026.12.03.770988

**Authors:** Daniel Ruiz-Reynés, Lendert Gelens

## Abstract

The early embryonic cell cycle is driven by a cytoplasmic cyclin B–Cdk1 relaxation oscillator. However, experiments in frog egg extracts show that the presence of a nucleus can lengthen the period, increasingly so as the nucleus grows. To explore possible mechanisms, we analyze a minimal two-compartment model in which nucleus and cytoplasm each carry a bistable cyclin B–Cdk1 switch, coupled by cyclin B import and export and by nuclear envelope breakdown. The period is set by the compartment that activates first, provided its activation is sufficient to trigger the other through coupling. It increases with nuclear volume while the nucleus activates first and peaks when both compartments activate together. We derive an analytical estimate of the nuclear volume at which the period peaks. A wider nuclear switch, as expected from higher nuclear Wee1 activity, makes the period more sensitive to nuclear volume but narrows the range over which oscillations persist, revealing a trade-off between tunability and robustness. Finally, at fixed nuclear volume the model cannot buffer the period against changes in cyclin B synthesis, whereas coupling nuclear size to the synthesis rate offers a candidate explanation for such buffering.

**Author summary:** Cells divide through a biochemical oscillator that coordinates the accumulation and degradation of cyclin B, but how the nucleus and cytoplasm jointly determine its timing remains unclear. We wanted to understand how nuclear size and interactions between these two compartments influence the cell-cycle period.

We developed a mathematical model in which the nucleus and cytoplasm each contain a switch-like activation of the main mitotic kinase in each compartment, coupled through cyclin B transport and nuclear envelope breakdown. We found that the cell-cycle period is determined by the compartment that reaches its activation threshold first. As nuclear volume increases, the period initially lengthens, reaches a maximum when both compartments activate nearly simultaneously, and then decreases. By viewing the nucleus and cytoplasm as interconnected oscillators, our model provides a mechanistic explanation of when and how the nucleus controls cell cycle timing, with potential relevance to other biological systems. We also found that nuclear switch properties influence both the sensitivity of the period to nuclear size and the robustness of oscillations, while linking nuclear growth to cyclin B synthesis can buffer changes in cell-cycle timing.

Together, these results provide a framework for understanding how nuclear size regulates cell cycle timing and generate experimentally testable predictions for coupled cell-cycle oscillators.

## 1 Introduction

In eukaryotic cells, the nucleus separates the genome from the cytoplasm, where most proteins, including cell cycle regulators, are synthesized [1]. Beyond storing DNA, the nucleus actively regulates processes such as cell division by importing regulators in a timely manner and responding to cytoplasmic signals. In early embryos, the characteristic time of the cell division cycle is predominantly determined by the accumulation rate of these regulators [2, 3], which leads to nuclear envelope breakdown (NEB). How processes in the nucleus and the cytoplasm jointly set the pace of the cell cycle, however, is less well understood.

The division of the cell is coordinated by the main cell cycle regulator cyclin B, which is progressively synthesized during interphase in the cytoplasm and rapidly binds cyclin-dependent kinase 1 (Cdk1) to form the cyclin B-Cdk1 complex. At a threshold level, the complex rapidly activates, triggering NEB and entry into mitosis. High cyclin B-Cdk1 activity then activates the anaphase-promoting complex/cyclosome (APC/C), which targets cyclin B for degradation by the proteasome, returning cyclin B-Cdk1 activity to low levels. This autonomous biochemical oscillator has been reconstituted in cell-free extracts [2–8] even in the absence of nuclei, demonstrating the ability of the cytoplasm to sustain the cell cycle. In cells, however, cyclin B-Cdk1 and its regulators are not uniformly distributed, but undergo regulated partitioning between the nucleus and the cytoplasm.

Import and export of regulators such as cyclin B and Cdk1 are mediated by nuclear transport receptors, which recognize specific nuclear localization signals and nuclear export signals [9–13]. The nuclear envelope acts as a selective barrier, allowing the passage of small molecules while restricting larger proteins, thereby maintaining the distinct biochemical environments of the nucleus and cytoplasm.

The interplay between nuclear and cytoplasmic compartments is further complicated by the dynamic localization of key cell cycle regulators [14–17]. Wee1 and Cdc25C, for example, exhibit nuclear-cytoplasmic localization that is tightly controlled during interphase and mitotic entry. Wee1 localizes to the nucleus and inhibits premature activation of Cdk1, while Cdc25C remains cytoplasmic until the onset of mitosis, when it translocates to the nucleus just before NEB [18–20]. Cyclin B1 is synthesized in the cytoplasm and, bound to Cdk1, rapidly enters the nucleus prior to NEB. This regulated translocation generates an ultrasensitive, switch-like response, ensuring abrupt mitotic entry, and is further reinforced by spatial positive feedback [21, 22].

NEB is also a critical event in the cell cycle, marking the transition from interphase to mitosis. During NEB, the nuclear envelope disassembles, allowing cytoplasmic and nuclear contents to mix [23, 24]. The timing of NEB is tightly regulated by the activity of cyclin B-Cdk1, which phosphorylates components of the nuclear envelope, leading to its disassembly [23, 25, 26].

These compartment-specific processes have measurable consequences for cell cycle timing. Using Förster resonance energy transfer (FRET) biosensors to report cyclin B-Cdk1 activity [27, 28], the dynamics of the biochemical oscillator have been experimentally characterized when compartmentalized by the nucleus [29, 30]. Moreover, adding nuclei to cell-free extracts encapsulated in droplets increases the cell cycle period by roughly 20–30 min, and the period lengthens further as the nuclei grow [31]. The robustness of this scaling with the nuclear-cytoplasmic ratio in the face of different perturbations suggests that nuclear compartmentalization itself contributes to the elongation of the cell cycle, in addition to known contributions from DNA replication, checkpoint activation and zygotic transcription. Although nuclear-cytoplasmic compartmentalization has been proposed to affect the robustness and timing of mitotic entry [29, 32], the mechanism by which nuclear size sets the period remains incompletely understood. This is particularly intriguing given that CDK has been shown to activate in the nucleus several minutes before the cytoplasm in fission yeast [30], and that the nucleus acts as a pacemaker in spatially extended Xenopus extracts [8, 33], accelerating local mitotic entry and triggering mitotic waves that propagate through the cytoplasm and entrain the whole system [34].

Several models have previously addressed aspects of nuclear-cytoplasmic dynamics, each with distinct focuses and assumptions. For instance, Terasaki et al. [24] computationally described NEB, but did not explore its impact on cell cycle dynamics. Kim and Elbaum [35] developed kinetic models for nuclear transport, while Rollin et al. [36] investigated the physical basis of cell size scaling laws, which are relevant for understanding how compartment volumes influence cellular processes. In the context of circadian rhythms, Chae et al. [37] modeled compartmentalized systems to explain the precise timing of nuclear entry, and Shindo et al. [38] used mathematical modeling to investigate different modes of nuclear import. Models by Novak, Tyson, and collaborators [39–42] explicitly account for cell mass, which increases nuclear accumulation, providing a framework for linking cell growth to cell cycle progression. Most closely related to the present work, Rombouts and Gelens [32] modeled coupled nuclear-cytoplasmic bistable switches, showing that regulated protein shuttling can improve the robustness and accuracy of cell cycle transitions.

Here, we build on this work and on our previous compartment model introduced in [31], where the model conceptually captured experimental observations. We analyze it systematically to determine how nuclear volume, transport rates and switch properties set the cell cycle period. We show that the period is set by whichever compartment first reaches its activation threshold, and derive an analytical estimate of the nuclear volume at which the period is maximal. We then show that the asymmetry between the nuclear and cytoplasmic switches, as set for instance by nuclear Wee1, trades off the sensitivity of the period to nuclear volume against the robustness of oscillations. Finally, we ask whether the nucleus can buffer the period against changes in the cyclin B synthesis rate.

## 2 Results

### 2.1 A two-compartment model of the cell cycle oscillator

#### 2.1.1 The cytoplasmic cell cycle oscillator

We start from a model of the embryonic cell cycle oscillator in a well-mixed cytoplasm [43] (Fig. 1A–C). Cyclin B is synthesized at a constant rate and rapidly binds Cdk1. The activity of the resulting complex is regulated by positive feedback through Wee1, Myt1 and Cdc25 [4, 44], and by negative feedback through the APC/C, which targets cyclin B for degradation [6]; APC/C activation is itself switch-like [45–47]. The positive feedback makes the response of cyclin B-Cdk1 activity to cyclin B S-shaped and bistable (Fig. 1B). During interphase, cyclin B accumulates along the low-activity branch of this switch until it reaches the upper threshold, where cyclin B-Cdk1 activates abruptly and the cell enters mitosis. The APC/C then degrades cyclin B until the lower threshold is reached, cyclin B-Cdk1 inactivates, and a new interphase begins. The system therefore behaves as a relaxation oscillator (Fig. 1C) whose period is dominated by interphase, and thus by the synthesis rate and the activation threshold. Because the width of the switch depends on the levels of regulators such as Wee1 and Cdc25, changes in their concentration, during development or upon perturbation, alter the period [48].

**Fig 1.**
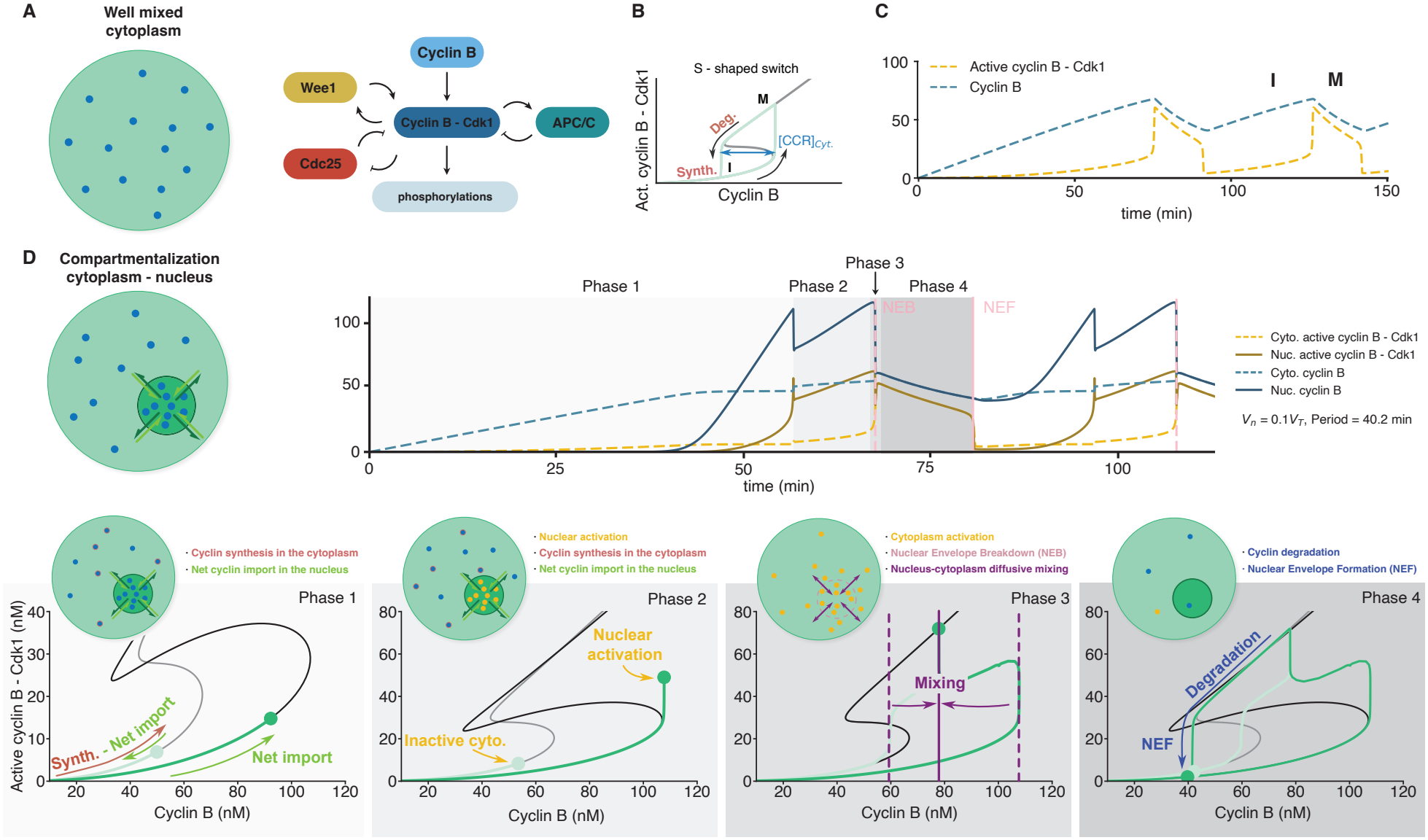
From a cytoplasmic oscillator to a compartmentalized oscillator. (A) Well-mixed cytoplasm and the core regulatory network: cyclin B binds Cdk1, whose activity is regulated by positive feedback through Wee1 and Cdc25 and by negative feedback through the APC/C. (B) The positive feedback yields an S-shaped, bistable response of cyclin B-Cdk1 activity to cyclin B, whose width is controlled by cell-cycle regulators (CCR). Cyclin B accumulates by synthesis in interphase (I) and is degraded in mitosis (M), producing a relaxation oscillation around the switch. (C) Time series of cyclin B (blue) and active cyclin B-Cdk1 (yellow) in the single-compartment model. (D) Compartmentalized oscillator with nuclear volume fraction *V*_*n*_*/V*_*T*_ = 0.1 and import/export rates *k*_*c,i*_ = 7.95 ×10^*−*1^ min^*−*1^ *µ*m^*−*2^, *k*_*c,e*_ = 4.77× 10^*−*1^ min^*−*1^ *µ*m^*−*2^. Top: time series of cyclin B (blue) and active cyclin B-Cdk1 (yellow) in the nucleus (solid) and cytoplasm (dashed); shading and vertical lines indicate the four phases, NEB and NEF. Bottom: phase-plane trajectories of the nucleus (dark green) and cytoplasm (light green), with the nuclear (black) and cytoplasmic (gray) cyclin B-Cdk1 switches, and schematics of each phase. Phase 1: Cyclin B synthesis in the cytoplasm and net import into the nucleus. Phase 2: Activation of nuclear cyclin B-Cdk1 while the cytoplasm remains inactive. Phase 3: NEB and mixing of nuclear and cytoplasmic contents. Phase 4: Cyclin B degradation, inactivation and nuclear envelope re-formation (NEF). All other parameters as in Table 1.

#### 2.1.2 Adding a nuclear compartment

To include the nucleus, we use the two-compartment extension of this model introduced in [31] (Fig. 1D). The cytoplasm and the nucleus each carry their own cyclin B-Cdk1 and APC/C switches, and differ in three respects: cyclin B is synthesized only in the cytoplasm; the nuclear cyclin B-Cdk1 switch is wider and positioned at higher cyclin B levels, reflecting the nuclear enrichment of Cdk1 inhibitors such as Wee1 [19, 20] and consistent with the higher cyclin threshold and stronger bistable response measured in the nucleus of fission yeast [30]; and the two compartments have different volumes. Because cyclin B is produced only in the cytoplasm, the nucleus does not oscillate on its own: the system remains a single oscillator, but its activation step is now distributed over two coupled bistable switches.

In each compartment *α* ∈ {*c, n*} (cytoplasm and nucleus), we follow the concentrations of cyclin B (*c*_*α*_) and active cyclin B-Cdk1 (*c*1_*α*_), and the APC/C activity (*a*_*α*_). Compared to [43], where the active fraction *c*1*/c* was used, we take the concentration of active cyclin B-Cdk1 as a dynamical variable, assuming that Cdk1 activation is fast compared to the other processes. The dynamics are given by:

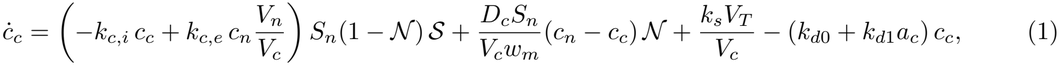

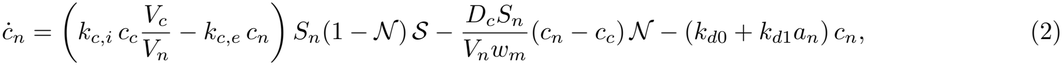

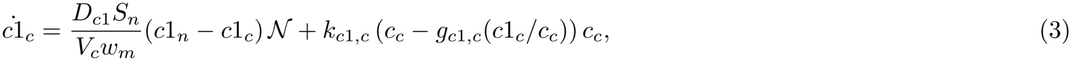

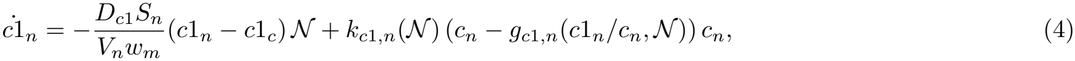

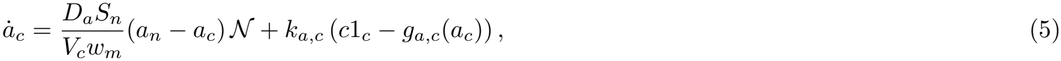

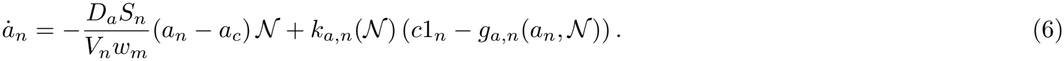

##### Synthesis and degradation

Cyclin B is synthesized in the cytoplasm at rate *k*_*s*_, defined per total volume *V*_*T*_, and degraded in both compartments at rate *k*_*d*0_ + *k*_*d*1_*a*_*α*_, the sum of a basal and an APC/C-dependent term.

##### Transport across the nuclear envelope

While the nuclear envelope is intact, only cyclin B is exchanged between compartments, through import and export at rates *k*_*c,i*_ and *k*_*c,e*_ per unit nuclear surface. Assuming a spherical nucleus, the surface is 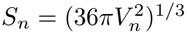, and the volume ratios in Eqs. (1)–(2) ensure mass conservation between compartments of different size. The total volume *V*_*T*_ = *V*_*c*_ + *V*_*n*_ is kept constant and corresponds to a cylindrical droplet, 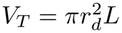, with droplet radius *r*_*d*_ and chamber height *L*, as in the experiments of [31]. The nuclear volume fraction *V*_*n*_*/V*_*T*_ is the main control parameter of this study. Import is enhanced by spatial positive feedback [21], which we describe by a steep Hill function of cytoplasmic cyclin B,

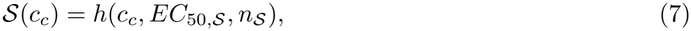

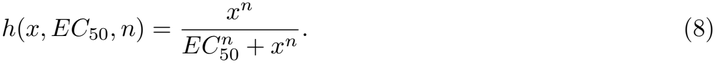

##### Nuclear envelope breakdown and re-formation

The state of the nuclear envelope is described by *N* ∈ [0, 1]. For an intact envelope (*N* = 0), exchange occurs only by import and export; for a broken envelope (*N* = 1), transport is switched off and all species exchange by diffusion, with coefficients *D*_*β*_ (*β* ∈ {*c, c*1, *a*}) across an effective membrane width *w*_*m*_. For simplicity, we use the same diffusion coefficient for all three species, typical of proteins of 70–250 kDa [49, 50]. NEB is triggered when the active fraction of cyclin B-Cdk1 exceeds a threshold *EC*_50,*N*_ in either compartment:

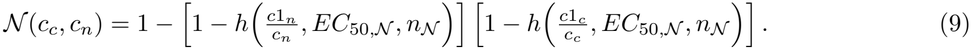

When activity falls below this threshold at the end of mitosis, *N* returns to zero and the nuclear envelope re-forms (NEF).

##### Bistable switches

The activation of cyclin B-Cdk1 and of the APC/C follow cubic bistable response curves,

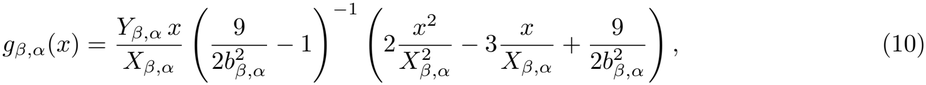

where *β* = *c*1 refers to the cyclin B-Cdk1 switch and *β* = *a* to the APC/C switch. The parameter *b*_*β,α*_ ∈ [0, 2] sets the width of the bistable region, and *X*_*β,α*_ and *Y*_*β,α*_ set its position along the horizontal and vertical axes. The nuclear cyclin B-Cdk1 switch is wider (*b*_*c*1,*n*_ *> b*_*c*1,*c*_) and positioned at higher cyclin B levels (*Y*_*c*1,*n*_ *> Y*_*c*1,*c*_) than the cytoplasmic one. To ensure that the nucleus becomes indistinguishable from the cytoplasm after NEB, the nuclear parameters interpolate linearly between their interphase and cytoplasmic values as a function of *N* :

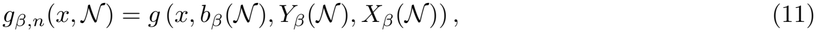

with

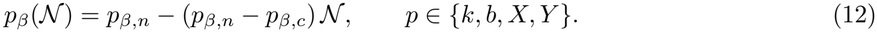

Parameter values are listed in Table 1 and were taken from the literature where available.

**Table 1.**
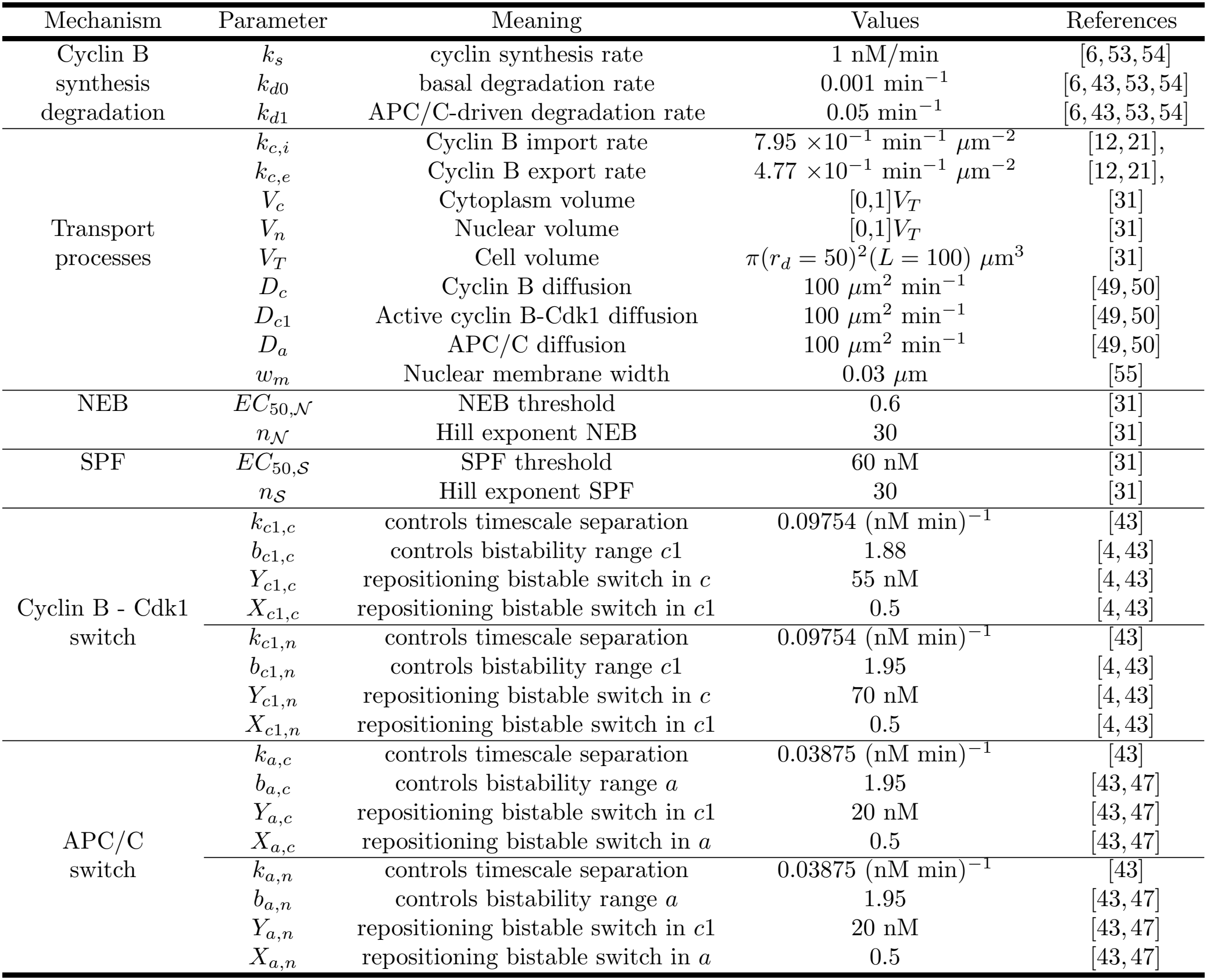
Parameters used in the compartment cell cycle oscillator model (1)-(6).

| Mechanism | Parameter | Meaning | Values | References |
|---|---|---|---|---|
| Cyclin B synthesis degradation | *k*<sub>*s*</sub> | cyclin synthesis rate | 1 nM/min | [6,53,54] |
|  | *k*<sub>*d*0</sub> | basal degradation rate | 0.001 min<sup>-1</sup> | [6,43,53,54] |
|  | *k*<sub>*d*1</sub> | APC/C-driven degradation rate | 0.05 min<sup>-1</sup> | [6,43,53,54] |
| Transport processes | *k*<sub>*c*,*i*</sub> | Cyclin B import rate | 7.95 ×10<sup>-1</sup> min<sup>-1</sup> *µ*m<sup>-2</sup> | [12,21], |
|  | *k*<sub>*c*,*e*</sub> | Cyclin B export rate | 4.77 ×10<sup>-1</sup> min<sup>-1</sup> *µ*m<sup>-2</sup> | [12,21], |
|  | *V*<sub>*c*</sub> | Cytoplasm volume | [0,1]*V*<sub>*T*</sub> | [31] |
|  | *V*<sub>*n*</sub> | Nuclear volume | [0,1]*V*<sub>*T*</sub> | [31] |
|  | *V*<sub>*T*</sub> | Cell volume | *π*(*r*<sub>*d*</sub> = 50)<sup>2</sup>(*L* = 100) *µ*m<sup>3</sup> | [31] |
|  | *D*<sub>*c*</sub> | Cyclin B diffusion | 100 *µ*m<sup>2</sup> min<sup>-1</sup> | [49,50] |
|  | *D*<sub>*c*1</sub> | Active cyclin B-Cdk1 diffusion | 100 *µ*m<sup>2</sup> min<sup>-1</sup> | [49,50] |
|  | *D*<sub>*a*</sub> | APC/C diffusion | 100 *µ*m<sup>2</sup> min<sup>-1</sup> | [49,50] |
|  | *w*<sub>*m*</sub> | Nuclear membrane width | 0.03 *µ*m | [55] |
| NEB | *EC*<sub>50,𝒩</sub> | NEB threshold | 0.6 | [31] |
|  | *n*<sub>𝒩</sub> | Hill exponent NEB | 30 | [31] |
| SPF | *EC*<sub>50,𝒮</sub> | SPF threshold | 60 nM | [31] |
|  | *n*<sub>𝒮</sub> | Hill exponent SPF | 30 | [31] |
| Cyclin B - Cdk1 switch | *k*<sub>*c*1,*c*</sub> | controls timescale separation | 0.09754 (nM min)<sup>-1</sup> | [43] |
|  | *b*<sub>*c*1,*c*</sub> | controls bistability range *c*1 | 1.88 | [4,43] |
|  | *Y*<sub>*c*1,*c*</sub> | repositioning bistable switch in *c* | 55 nM | [4,43] |
|  | *X*<sub>*c*1,*c*</sub> | repositioning bistable switch in *c*1 | 0.5 | [4,43] |
|  | *k*<sub>*c*1,*n*</sub> | controls timescale separation | 0.09754 (nM min)<sup>-1</sup> | [43] |
|  | *b*<sub>*c*1,*n*</sub> | controls bistability range *c*1 | 1.95 | [4,43] |
|  | *Y*<sub>*c*1,*n*</sub> | repositioning bistable switch in *c* | 70 nM | [4,43] |
|  | *X*<sub>*c*1,*n*</sub> | repositioning bistable switch in *c*1 | 0.5 | [4,43] |
| APC/C switch | *k*<sub>*a*,*c*</sub> | controls timescale separation | 0.03875 (nM min)<sup>-1</sup> | [43] |
|  | *b*<sub>*a*,*c*</sub> | controls bistability range *a* | 1.95 | [43,47] |
|  | *Y*<sub>*a*,*c*</sub> | repositioning bistable switch in *c*1 | 20 nM | [43,47] |
|  | *X*<sub>*a*,*c*</sub> | repositioning bistable switch in *a* | 0.5 | [43,47] |
|  | *k*<sub>*a*,*n*</sub> | controls timescale separation | 0.03875 (nM min)<sup>-1</sup> | [43] |
|  | *b*<sub>*a*,*n*</sub> | controls bistability range *a* | 1.95 | [43,47] |
|  | *Y*<sub>*a*,*n*</sub> | repositioning bistable switch in *c*1 | 20 nM | [43,47] |
|  | *X*<sub>*a*,*n*</sub> | repositioning bistable switch in *a* | 0.5 | [43,47] |

#### 2.1.3 One cycle of the compartmentalized oscillator

Fig. 1D illustrates one cycle of the compartmentalized oscillator for *V*_*n*_*/V*_*T*_ = 0.1, which can be divided into four phases. In *phase 1*, cyclin B synthesized in the cytoplasm accumulates. Once cytoplasmic cyclin B approaches the threshold of the spatial positive feedback, net import concentrates cyclin B in the nucleus, where it rises quickly because of the small nuclear volume, while cytoplasmic cyclin B levels off. Both compartments move along the low-activity branches of their respective switches (Fig. 1D). In *phase 2*, nuclear cyclin B crosses the upper threshold of the nuclear switch and nuclear cyclin B-Cdk1 activates, while the cytoplasm is still below its own activation threshold. In *phase 3*, high nuclear activity has pulled cytoplasmic activity to the threshold and both compartments commit to mitosis triggering NEB. Nuclear and cytoplasmic contents mix and their concentrations converge. In *phase 4*, active cyclin B-Cdk1 activates the APC/C, which degrades cyclin B. When activity falls below the NEB threshold, the nuclear envelope re-forms, the nuclear switch recovers its interphase shape, and a new cycle begins.

In this example, the nucleus reaches its threshold first and helps trigger mitotic entry in the cytoplasm. A similar order of events has been observed in fission yeast, where CDK activates first in the nucleus, which has a higher cyclin threshold, and active cyclin–CDK then triggers activation of the cytoplasm [30]. This order is not fixed: it depends on the nuclear volume, the transport rates and the properties of the two switches. In the following sections, we analyze how these factors determine which compartment activates first, and how this sets the cell cycle period.

### 2.2 The cell cycle period depends non-monotonically on nuclear volume

Nuclear volume affects the cell cycle period through its effect on how fast cyclin B accumulates in each compartment. During interphase, cyclin B accumulates along the low-activity branch of each compartment’s bistable switch. When the nucleus is small, net import depletes the cytoplasm, while the small nuclear volume makes the nuclear cyclin B concentration rise quickly. As a result, the nucleus reaches its activation threshold before the cytoplasm, even though the nuclear switch is wider. When the nucleus is large, the nuclear cyclin B concentration rises more slowly, and the cytoplasm reaches its activation threshold first.

These two regimes are clearly visible when the period is computed as a function of the nuclear volume fraction *V*_*n*_*/V*_*T*_ (Fig. 2A) and the import rate *k*_*c,i*_ (Fig. 2B). For small nuclei (red hatched region), nuclear cyclin B-Cdk1 activates several minutes before the cytoplasm (Fig. 2C, i). Because the nucleus is small, the amount of active cyclin B-Cdk1 it contains is not sufficient to push the cytoplasm above its activation threshold. The system instead reaches a partial equilibrium, in which the nuclear envelope is partially open and some active complex leaks into the cytoplasm. Only when cytoplasmic cyclin B reaches its own threshold does the nuclear envelope break down completely and the cell commit to mitosis. As the nuclear volume increases, the interphase durations of the two compartments become more similar and the period increases, reaching a maximum when both compartments activate nearly simultaneously (Fig. 2C, ii–iii). For larger nuclei (green hatched region), the cytoplasm activates first and the period decreases again (Fig. 2C, iv). Near the maximum, whichever compartment activates first accelerates mitotic entry of the other.

**Fig 2.**
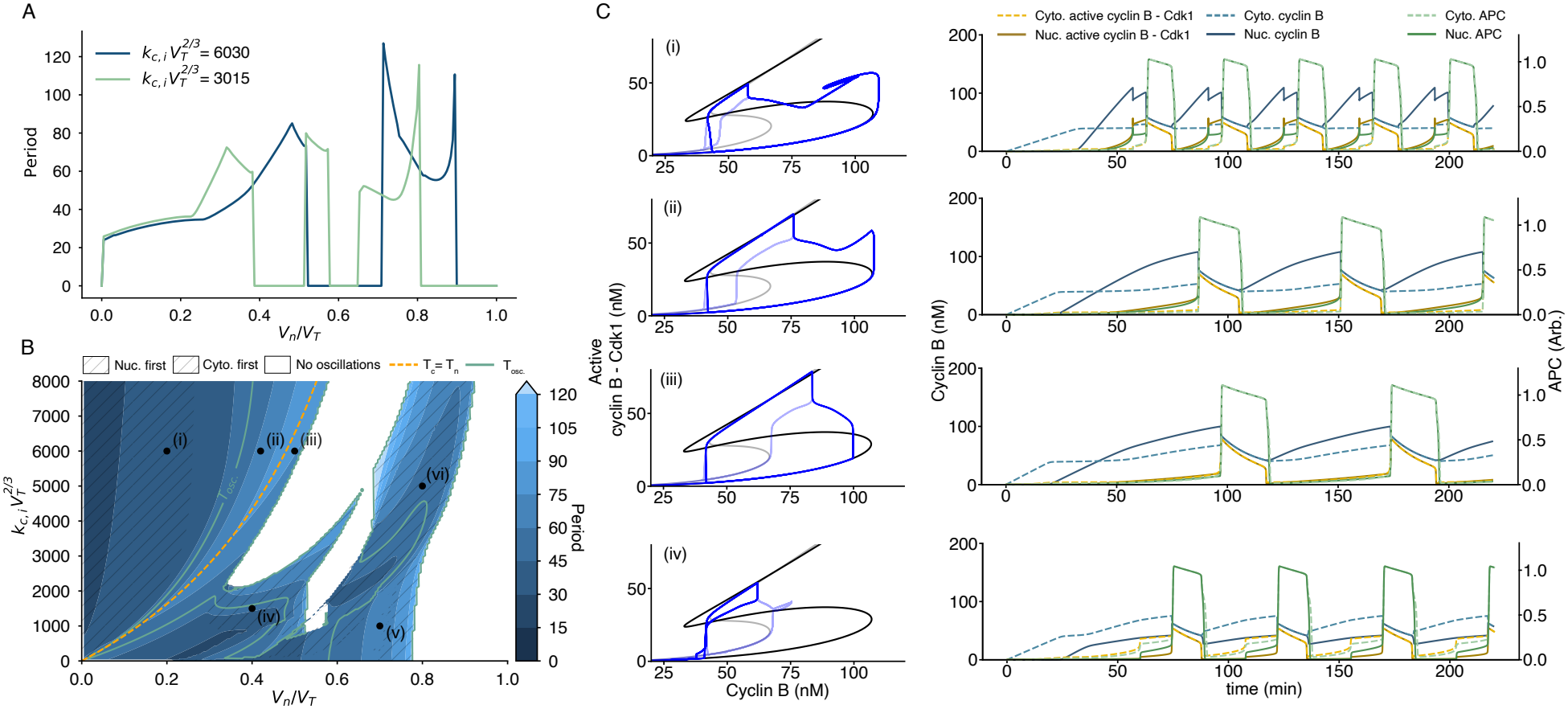
Nuclear volume controls the cell cycle period. (A) Cell cycle period as a function of the nuclear volume fraction *V*_*n*_ (relative to the total volume *V*_*T*_), for two values of the cytoplasmic import rate 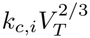 (6030, dark blue, and 3015 min^*−*1^, light green). The period varies non-monotonically with *V*_*n*_, with abrupt jumps marking transitions between the dynamical regimes discussed in the text. (B) Phase diagram of the cell cycle period (color scale) as a function of *V*_*n*_ and *k*_*c,i*_. The orange dashed line marks the nuclear volume 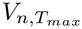 at which the interphase durations of the two compartments coincide (*T*_*c*_ = *T*_*n*_) and the period is maximal. The red hatched region indicates the regime in which the nucleus activates before the cytoplasm and mitotic entry waits on the cytoplasm; the green hatched region is where the cytoplasm activates first. The solid green contour marks *T*_*osc*_, the period of the single-compartment oscillator (i.e., without the nucleus), included for reference. Black dots labeled (i)-(vi) mark the parameter values used in (C) and in S1 Fig. (C) Phase-space trajectories (left; active cyclin B-Cdk1 versus cyclin B, together with the bistable response curves of the cytoplasm (gray) and the nucleus (black)) and corresponding time series (right; cyclin B in blue, active cyclin B-Cdk1 in yellow, APC/C activity in green, nucleus solid, cytoplasm dashed) for examples (i)-(iv) marked in (B), illustrating the progression from the nucleus-first regime at low *V*_*n*_ (i) to near-synchronous activation close to the 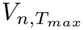 curve (ii, iii) and the cytoplasm-first regime at larger *V*_*n*_ (iv). Examples (v) and (vi), at even larger *V*_*n*_, correspond to the anomalous dynamics discussed in the text and are shown in the supplemental material in S1 Fig.

#### An analytical estimate of the maximal period

The position of this maximum can be understood from a simplified description of interphase, which dominates the period. During interphase, only synthesis, import and export matter. If synthesis is slow compared to transport, the total amount of cyclin B grows linearly in time, *c*_*T*_ (*t*) = *c*_*T*_ (0) + *k*_*s*_*t*, while import and export equilibrate quickly, so that *k*_*c,i*_ *c*_*c*_*V*_*c*_*/V*_*n*_ = *k*_*c,e*_ *c*_*n*_. The total cyclin B is then partitioned between the compartments according to the import-export ratio *k*_*ie*_ = *k*_*c,i*_*/k*_*c,e*_ and the volume fractions, and both concentrations increase proportionally in time. Starting from the cyclin B level *c*_*D*_ that remains after mitotic degradation, the times at which the cytoplasm and the nucleus reach their activation thresholds *c*_*A,c*_ and *c*_*A,n*_ are

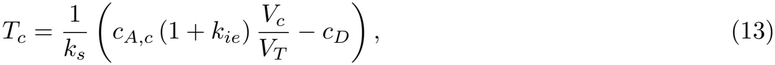

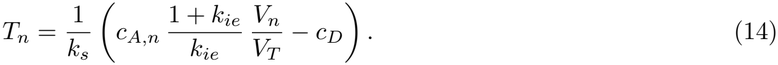

*T*_*n*_ increases and *T*_*c*_ decreases with nuclear volume. To a first approximation, the compartment that activates first sets the timing of mitotic entry, so the period is maximal when *T*_*c*_ = *T*_*n*_, which occurs at

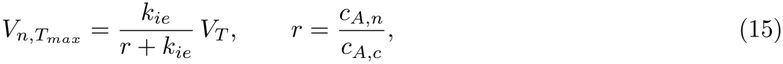

with a corresponding interphase duration

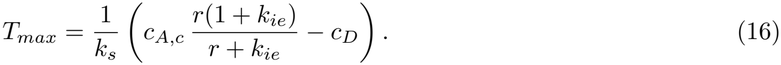

This approximation neglects mitosis, whose dynamics are much harder to treat analytically, and therefore does not give accurate values of the period itself. It does, however, accurately predict the nuclear volume at which the period is maximal (orange dashed line in Fig. 2B). The dependence of the period on nuclear volume, transport rates and activation thresholds is therefore set mainly by the duration of interphase.

#### Anomalous dynamics for large nuclei

For sufficiently large nuclei, a third regime appears that does not seem representative of physiological behavior (examples (v) and (vi) in Fig. 2B, shown in the Supporting information, S1 Fig). It mirrors the small-nucleus regime: now the cytoplasm waits for the nucleus. Because nuclear activity remains low while the envelope is partially open, cytoplasmic cyclin B is pulled down toward the nuclear level until nuclear cyclin B finally crosses its threshold and the compartments re-equilibrate (see S1 FigA). Avoiding this transient would require an effectively irreversible commitment to NEB once triggered, for instance through a refractory time or an additional bistable switch, at the cost of an extra parameter that must be tuned to the mitotic phase. In addition, because nuclear volume retunes the effective properties of both switches, the system can enter a state in which oscillations are sustained by only one switch (e.g., the APC/C switch), while cyclin B-Cdk1 activity shows only small-amplitude modulation (see S1 FigB). Such low-amplitude oscillations seem unlikely given the robustness of the cell cycle. These anomalous regimes are separated from regular oscillations by the appearance of a stable fixed point, at which the concentrations in each compartment settle to constant, though not necessarily equal, values. Non-oscillatory behavior can thus emerge once a second compartment is added to the single-compartment oscillator.

### 2.3 Nuclear Wee1 trades robustness for tunability of the period

Nuclear Wee1 activity sets the effective width of the nuclear bistable switch, and this width shapes how nuclear volume controls the cell cycle period. To isolate this effect, we set the nuclear switch parameters equal to the cytoplasmic ones, as expected when nuclear Wee1 is inhibited, so that the two compartments differ only in volume and in cyclin B synthesis (Fig. 3).

**Fig 3.**
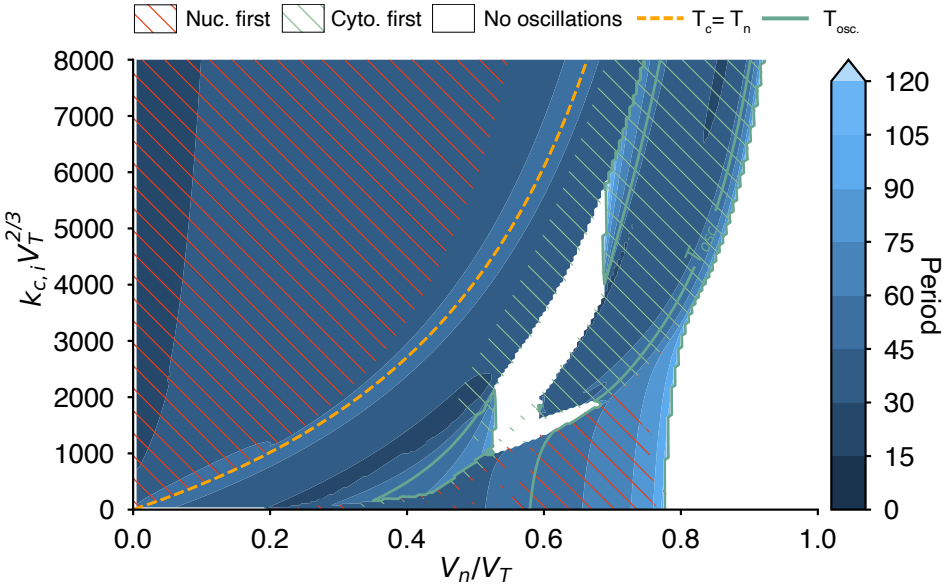
Equivalent bistable switches make oscillations more robust but reduce the dependence of the period on nuclear volume. Phase diagram of the cell cycle period (color scale) as a function of the nuclear volume fraction *V*_*n*_*/V*_*T*_ and the import rate *k*_*c,i*_, as in Fig. 2B, but with the nuclear switch parameters set equal to the cytoplasmic ones, as expected upon nuclear Wee1 inhibition. The orange dashed line marks 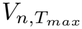 (Eq. 15), where the interphase durations of the two compartments coincide and the period is maximal. Red and green hatched regions indicate where the nucleus and the cytoplasm, respectively, activate first. The solid green contour marks *T*_*osc*_, the period of the single-compartment oscillator. Compared with Fig. 2B, the region of non-oscillatory and anomalous dynamics (white) is markedly reduced.

With equivalent switches, the activation thresholds of the two compartments become similar, *r* = *c*_*A,n*_*/c*_*A,c*_ ≈ 1. According to Eq. (15), a larger nuclear volume is then needed for the two compartments to reach comparable interphase durations, and the maximal period shifts to larger *V*_*n*_. Consequently, a larger region of parameter space falls into the regime in which the nucleus activates first (red hatched region). At the same time, oscillations persist over a wider range of nuclear volumes and import rates, and the region of non-oscillatory and anomalous dynamics shrinks (compare Fig. 3 with Fig. 2B).

The price of this robustness is a weaker dependence of the period on nuclear volume. The wider nuclear switch therefore amplifies the lengthening of the period as the nucleus grows. On its own, the small nuclear volume favors rapid activation of nuclear cyclin B-Cdk1 through a concentration effect; nuclear Wee1 counteracts this by delaying nuclear activation, giving the cell an additional, independent means to control the timing of mitotic entry. A wider nuclear switch thus makes the period more tunable by nuclear volume, at the cost of less robust oscillations. These predictions are consistent with experiments in egg extract, where Wee1 inhibition had no effect on the period in the absence of nuclei, but shortened the period and abolished its dependence on nuclear size when nuclei were present [31].

This result also raises a question. Experimentally, the nuclear-to-cytoplasmic volume ratio is small, whereas with equivalent switches the model requires comparable volumes in the two compartments to produce comparable interphase durations. Eq. (15) shows that a maximal period at small *V*_*n*_*/V*_*T*_ requires *r* ≫*k*_*ie*_, i.e., a nuclear switch that differs substantially from the cytoplasmic one to compensate for the large difference in volume. In principle, any mechanism that increases the effective asymmetry between the compartments, not only a difference in switch width, could play this compensating role. The relevant nuclear-to-cytoplasmic ratio may also be larger than geometrical estimates suggest (see Discussion).

### 2.4 Coupling nuclear size to cyclin B synthesis can buffer the period

In cell-free *Xenopus* extract droplets, adding back cyclin B mRNA to mRNA-depleted extract increases the translation rate and shortens the cell cycle period [29]. When nuclei form in the same droplets, the period depends less on the mRNA level: at low mRNA levels it is shorter than in droplets without nuclei, whereas at high mRNA levels larger nuclei form [29].

This buffering does not follow from the compartment model at fixed nuclear volume. According to Eqs. (13)–(14), both *T*_*c*_ and *T*_*n*_ scale as 1*/k*_*s*_. For any given *V*_*n*_, the period therefore retains the same 1*/k*_*s*_ dependence as without a nucleus; only the prefactor, set by *V*_*n*_, *k*_*ie*_ and the activation thresholds, changes (Fig. 4A). For the same reason, the nuclear volume at which the period is maximal, Eq. (15), is independent of *k*_*s*_ (vertical orange dashed line in Fig. 4A).

**Fig 4.**
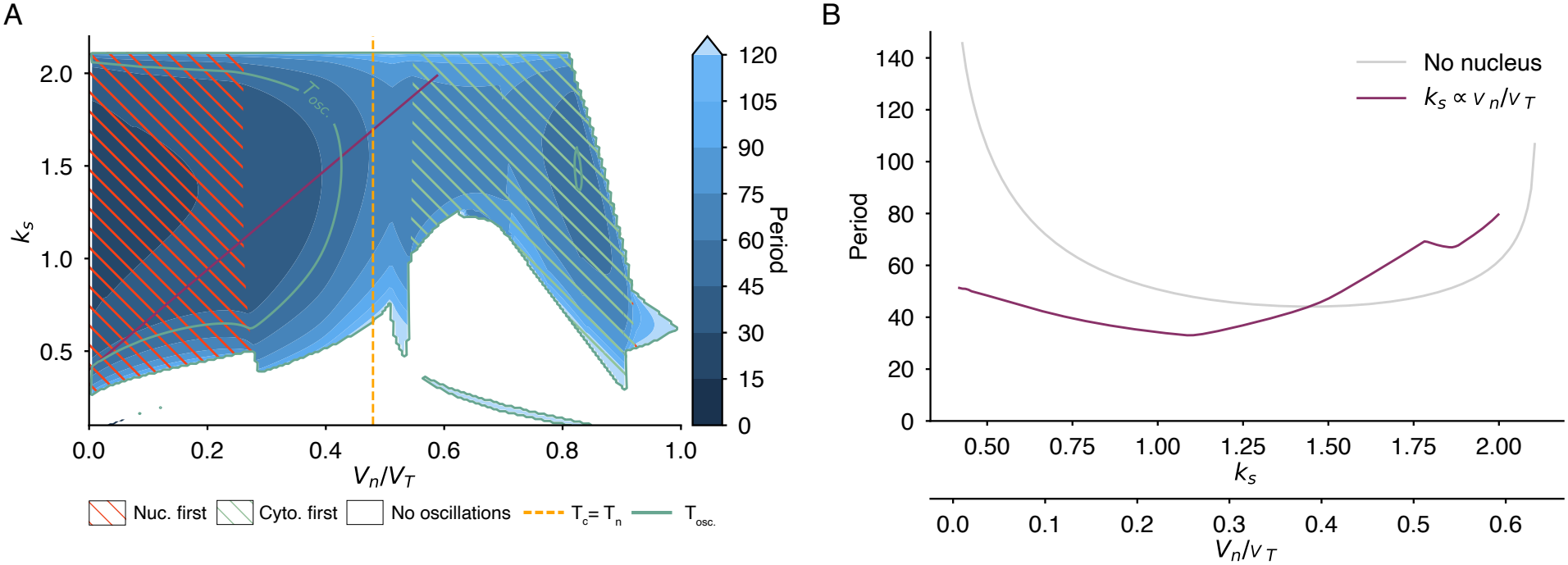
Coupling nuclear volume to the synthesis rate buffers the period. (A) Phase diagram of the cell cycle period (color scale) as a function of the nuclear volume fraction *V*_*n*_*/V*_*T*_ and the cyclin B synthesis rate *k*_*s*_, at fixed import and export rates. The red (green) hatched region indicates where the nucleus (cytoplasm) activates first, and the solid green contour marks *T*_*osc*_, the period of the single-compartment oscillator. The vertical orange dashed line marks 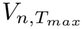, which is independent of *k*_*s*_ (Eq. 15). The diagonal line indicates the cut *k*_*s*_ = *γV*_*n*_ + *δ* (*γ* = 2.7 and *δ* = 0.4). (B) Period along this cut (purple), plotted as a function of *k*_*s*_ (top axis) and the corresponding *V*_*n*_*/V*_*T*_ (bottom axis), compared with the period of the single-compartment oscillator as a function of *k*_*s*_ (gray).

Nuclear size, however, is known to scale with the amount of cytoplasmic material available for nuclear growth [51, 52], consistent with the larger nuclei observed at high mRNA levels. If increasing *k*_*s*_ also increases the pool of material available to build the nucleus, *V*_*n*_ and *k*_*s*_ are not independent but increase together. We therefore consider a simple linear relationship, *k*_*s*_ = *γV*_*n*_ + *δ* with *γ* = 2.7 and *δ* = 0.4, which corresponds to a diagonal cut through the (*V*_*n*_, *k*_*s*_) phase diagram (Fig. 4A), and compare the period along this cut with that of the single-compartment oscillator (Fig. 4B).

Along this cut, the period varies much less with *k*_*s*_ than without a nucleus. As in the experiments, the period with a nucleus is shorter than without one at low synthesis rates, where the nucleus is small, and longer at high synthesis rates, where the nucleus is large. The increase in nuclear volume thus largely offsets the direct acceleration by faster cyclin B synthesis. Coupling nuclear size to the synthesis rate is therefore sufficient, in the model, to buffer the period against changes in cyclin B synthesis.

## 3 Discussion

Using a minimal two-compartment model, in which the nucleus and the cytoplasm each carry their own bistable cyclin B-Cdk1 switch coupled by import and export, we analyzed how the nucleus shapes the period of the cell cycle oscillator. This led us to three main results. First, the period is set by the compartment that reaches its activation threshold first and is maximal at a nuclear volume where both compartments activate together. A simple interphase approximation predicts this volume analytically (Fig. 2, Eq. 15). Second, the asymmetry between the nuclear and cytoplasmic switches, as set for instance by nuclear Wee1, trades robustness for tunability: a wider nuclear switch makes the period more sensitive to nuclear volume but narrows the range over which oscillations persist (Fig. 3). Third, at fixed nuclear volume, a faster cyclin B synthesis shortens the period just as it does without a nucleus, whereas coupling nuclear size to the synthesis rate can buffer the period against such changes (Fig. 4).

These results extend the conceptual picture proposed in [31] in several ways. The analytical estimate shows that the lengthening of the period with nuclear size is primarily an interphase effect, governed by the ratio of activation thresholds *r* and the import-export ratio *k*_*ie*_. The model also predicts that this lengthening is not unbounded: beyond 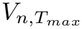, the cytoplasm activates first and the period decreases again. Moreover, the anomalous dynamics that appear for large nuclei, in which the envelope remains partially open and the compartments do not commit to mitosis together, suggest that a robust two-compartment oscillator requires an effectively irreversible commitment to mitosis. Experiments in fission yeast support this: there, the strong bistable response of the nucleus, maintained by Cdk1 Y15 feedback loops, allows active cyclin–CDK to leave the nucleus without collapse of nuclear CDK activity, whereas without these loops the nuclear mitotic state becomes prone to collapse [30]. In cells with an open mitosis, such irreversibility may additionally arise from the spatial nature of NEB itself: once the envelope becomes permeable, cytoplasmic cyclin B-Cdk1 enters the nucleus and further promotes envelope disassembly, a spatial positive feedback reinforced by the mechanical tearing of the nuclear lamina [21, 23, 25]. Biochemical switches downstream of cyclin B-Cdk1, such as the regulation of PP2A-B55 [45, 47], may further lock in mitotic entry. None of these mechanisms is captured by the model, in which the state of the envelope depends only on the instantaneous level of cyclin B-Cdk1 activity.

Finally, the robustness-tunability trade-off offers an interpretation of the Wee1 inhibition experiments [31]: removing the asymmetry between the compartments strongly reduces the dependence of the period on nuclear size, consistent with its loss upon Wee1 inhibition in extract, while leaving the cytoplasmic oscillator unaffected. It complements earlier work showing that nuclear-cytoplasmic shuttling can make cell cycle transitions more robust and accurate [32], by identifying a cost of compartmentalization in terms of the range of conditions that sustain oscillations.

A key open question is why the model requires nuclear volumes about an order of magnitude larger than those measured, a discrepancy already noted in [31]. Equation (15) makes this requirement explicit: for the period to peak at small *V*_*n*_*/V*_*T*_, the nuclear activation threshold must greatly exceed the cytoplasmic one relative to the import-export ratio (*r* ≫*k*_*ie*_). This points to three, not mutually exclusive, resolutions. The nuclear and cytoplasmic switches may differ more strongly than assumed here, through Wee1 or other regulators enriched in the nucleus; in fission yeast, phase-plane measurements indeed reveal a much wider orbit and a higher cyclin threshold in the nucleus than in the cytoplasm [30]. The effective volumes available to diffusing proteins may differ from geometric estimates [12]. Or the nucleus may act locally, initiating mitotic waves that propagate through the cytoplasm [8, 34], which a well-mixed compartment model cannot capture. A related limitation is that import and export are described as mass-action processes whose rate scales with nuclear surface without saturation. As the nucleus shrinks, the model’s surface-to-volume scaling makes exchange faster rather than slower, so that a very small nucleus does not become decoupled from the cytoplasm. Saturating transport would give a more realistic description of this limit, which is relevant for early *Xenopus* embryos where the N/C ratio is small, but quantitative data on transport kinetics at small nuclear volumes are needed to constrain it.

The buffering of the period against changes in cyclin B synthesis proposed here relies on an assumed linear coupling, *k*_*s*_ = *γV*_*n*_ + *δ*. This coupling is consistent with experiments in cycling extract droplets, where nuclei shorten the period at low cyclin B mRNA levels and grow larger at high mRNA levels [29]. Different values of *γ* would change how strongly the period is buffered. Whether this coupling is quantitatively sufficient remains to be tested by measuring how nuclear volume changes with the synthesis rate within individual droplets.

More generally, the model makes predictions that can be tested in such cycling extract droplets. First, the period should depend non-monotonically on nuclear size, with a maximum whose position depends on the import-export ratio but not on the synthesis rate; observing the decreasing branch would require nuclei larger than those typically formed in extract. Second, partial Wee1 inhibition should progressively reduce the dependence of the period on nuclear size, rather than abolish it abruptly. Measuring cyclin B levels, cyclin B-Cdk1 activity and nuclear size simultaneously, across a range of droplet sizes and nuclear densities, would allow these predictions, as well as the proposed coupling between nuclear size and synthesis rate, to be tested quantitatively.

## 4 Methods

### 4.1 Standard parameter set

The standard parameter set used throughout this work is summarized in Table 1. The table lists the symbol, definition, value, and source for each parameter. Unless otherwise indicated, all parameter values correspond to the range reported in the literature. Where experimental data were not available, values were estimated to reproduce the qualitative behavior of the system. Whenever a parameter is varied, all other parameters are kept fixed at their baseline values from Table 1, unless explicitly stated otherwise. Numerical simulations have been performed by rescaling the parameters such that the total volume *V*_*T*_ is set to one.

### 4.2 Software and algorithms

All numerical simulations and analyses were performed in Python 3, using NumPy for array operations, SciPy for numerical integration and signal processing, and Matplotlib for figure generation. The dynamical equations were integrated with `scipy.integrate.odeint`, an adaptive solver for systems of ordinary differential equations, on uniform time grids. To characterize oscillatory solutions, each trajectory was integrated until periodic behavior was reached; the initial transient was discarded, and the period was computed as the average distance between successive peaks of the total cyclin B–Cdk1 signal, detected with `scipy.signal.find_peaks` using a prominence threshold of 0.75 on the min–max normalized signal. Solutions whose peak-to-peak amplitude fell below 10^*−*4^ for all variables were classified as non-oscillatory. In addition to period and amplitudes, the fraction of interphase spent in partial NEB was computed for the final period of each limit cycle. Interphase was defined as the interval between the point of minimal combined cytoplasmic/nuclear activation and the first crossing of the NEB threshold *EC*_50_ by either activation fraction.

**Fig S1.**
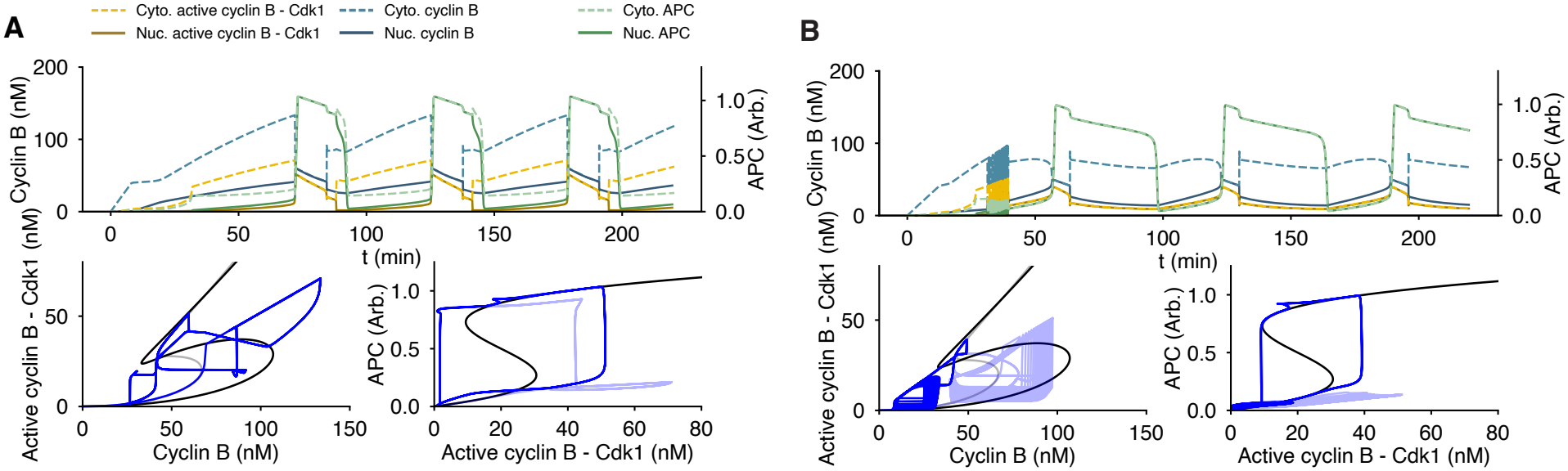
Anomalous dynamics at large nuclear volume. Phase-space trajectories and time series for examples (v) (A) and (vi) (B) marked in Fig. 2B, with the same layout and color code as Fig. 2C. (A) Transient partial equilibration of the two compartments while the nuclear envelope remains partially open and cytoplasmic cyclin B is pulled down toward the nuclear level before the compartments re-equilibrate (*V*_*n*_*/V*_*T*_ = 0.7, *k*_*c,i*_ = 1000). (B) Low-amplitude oscillations sustained mainly by the APC/C switch, with only small modulations of cyclin B-Cdk1 activity (*V*_*n*_*/V*_*T*_ = 0.8, *k*_*c,i*_ = 5000).

Within this interval, partial NEB activity was evaluated as the time fraction of partial NEB which was then signed according to which compartment was more active. In the phase diagrams, parameter regions were classified as exhibiting significant partial NEB when the absolute value of the signed fraction exceeded 0.05; positive and negative values indicated nuclear- and cytoplasmic-led activation, respectively. Source code for the model is available at https://gitlab.kuleuven.be/gelenslab/publications/compartmentmodel.

## Supporting information

## Acknowledgments

We are grateful to the members of the Gelens lab for useful discussions.

## Author Contributions

**Conceptualization:** Daniel Ruiz-Reynés, Lendert Gelens.

**Formal analysis:** Daniel Ruiz-Reynés.

**Funding acquisition:** Daniel Ruiz-Reynés, Lendert Gelens.

**Investigation:** Daniel Ruiz-Reynés.

**Methodology:** Daniel Ruiz-Reynés.

**Software:** Daniel Ruiz-Reynés.

**Supervision:** Lendert Gelens.

**Visualization:** Daniel Ruiz-Reynés.

**Writing original draft:** Daniel Ruiz-Reynés, Lendert Gelens.

**Writing review & editing:** Daniel Ruiz-Reynés, Lendert Gelens.

## References

1. Morgan DO. The Cell Cycle: Principles of Control. London: New Science Press; 2007.

2. Murray AW, Kirschner MW. Cyclin synthesis drives the early embryonic cell cycle. Nature. 1989;339(6222):275–280. doi:10.1038/339275a0.

3. Murray AW, Solomon MJ, Kirschner MW. The role of cyclin synthesis and degradation in the control of maturation promoting factor activity. Nature. 1989;339(6222):280–286. doi:10.1038/339280a0.

4. Pomerening JR, Sontag ED, Ferrell JE. Building a cell cycle oscillator: hysteresis and bistability in the activation of Cdc2. Nature Cell Biology. 2003;5(4):346–351. doi:10.1038/ncb954.

5. Pomerening JR, Kim SY, Ferrell JE Jr. Systems-Level Dissection of the Cell-Cycle Oscillator: Bypassing Positive Feedback Produces Damped Oscillations. Cell. 2005;122(4):565–78. doi:10.1016/j.cell.2005.06.016.

6. Yang Q, Ferrell JE. The Cdk1–APC/C cell cycle oscillator circuit functions as a time-delayed, ultrasensitive switch. Nature Cell Biology. 2013;15(5):519–525. doi:10.1038/ncb2737.

7. Guan Y, Li Z, Wang S, Barnes PM, Liu X, Xu H, et al. A robust and tunable mitotic oscillator in artificial cells. eLife. 2018;7:e33549. doi:10.7554/eLife.33549.

8. Nolet FE, Vandervelde A, Vanderbeke A, Piñeros L, Chang JB, Gelens L. Nuclei determine the spatial origin of mitotic waves. eLife. 2020;9:e52868. doi:10.7554/eLife.52868.

9. Ullman KS, Powers MA, Forbes DJ. Nuclear Export Receptors: From Importin to Exportin. Cell. 1997;90(6):967–70. Publisher: Elsevier. doi:10.1016/S0092-8674(00)80361-X.

10. Hagting A, Karlsson C, Clute P, Jackman M, Pines J. MPF localization is controlled by nuclear export. The EMBO Journal. 1998;17(14):4127–38. doi:10.1093/emboj/17.14.4127.

11. Hagting A, Jackman M, Simpson K, Pines J. Translocation of cyclin B1 to the nucleus at prophase requires a phosphorylation-dependent nuclear import signal. Current Biology. 1999;9(13):680–9. doi:10.1016/S0960-9822(99)80308-X.

12. Durrieu L, Bush A, Grande A, Johansson R, Janzén D, Katz A, et al. Characterization of cell-to-cell variation in nuclear transport rates and identification of its sources. iScience. 2023;26(1):105906. doi:10.1016/j.isci.2022.105906.

13. Cautain B, Hill R, de Pedro N, Link W. Components and regulation of nuclear transport processes. The FEBS Journal. 2014;282(3):445–62. doi:10.1111/febs.13163.

14. Li J, Meyer AN, Donoghue DJ. Nuclear localization of cyclin B1 mediates its biological activity and is regulated by phosphorylation. Proceedings of the National Academy of Sciences. 1997;94(2):502–7. doi:10.1073/pnas.94.2.502.

15. Yang J, Bardes ES, Moore JD, Brennan J, Powers MA, Kornbluth S. Control of cyclin B1 localization through regulated binding of the nuclear export factor CRM1. Genes & development. 1998;12(14):2131–43. doi:10.1101/gad.12.14.2131.

16. Draviam VM, Orrechia S, Lowe M, Pardi R, Pines J. The localization of human cyclins B1 and B2 determines CDK1 substrate specificity and neither enzyme requires MEK to disassemble the Golgi apparatus. The Journal of cell biology. 2001;152(5):945–58. doi:10.1083/jcb.152.5.945.

17. Toyoshima-Morimoto F, Taniguchi E, Shinya N, Iwamatsu A, Nishida E. Polo-like kinase 1 phosphorylates cyclin B1 and targets it to the nucleus during prophase. Nature. 2001;410(6825):215–20. doi:10.1038/35065617.

18. Toyoshima-Morimoto F, Taniguchi E, Nishida E. Plk1 promotes nuclear translocation of human Cdc25C during prophase. EMBO reports. 2002;3(4):341–8. doi:10.1093/embo-reports/kvf069.

19. Baldin V, Ducommun B. Subcellular localisation of human wee1 kinase is regulated during the cell cycle. Journal of Cell Science. 1995;108(6):2425–32. doi:10.1242/jcs.108.6.2425.

20. Heald R, McLoughlin M, McKeon F. Human wee1 maintains mitotic timing by protecting the nucleus from cytoplasmically activated Cdc2 kinase. Cell. 1993;74(3):463–74. doi:10.1016/0092-8674(93)80048-J.

21. Santos SM, Wollman R, Meyer T, Ferrell J. Spatial Positive Feedback at the Onset of Mitosis. Cell. 2012;149(7):1500–1513. doi:10.1016/j.cell.2012.05.028.

22. Ferrell JE. How regulated protein translocation can produce switch-like responses. Trends in biochemical sciences. 1998;23(12):461–5. doi:10.1016/s0968-0004(98)01316-4.

23. Dantas M, Oliveira A, Aguiar P, Maiato H, Ferreira JG. Nuclear tension controls mitotic entry by regulating cyclin B1 nuclear translocation. Journal of Cell Biology. 2022;221(12):e202205051. doi:10.1083/jcb.202205051.

24. Terasaki M, Campagnola P, Rolls MM, Stein PA, Ellenberg J, Hinkle B, et al. A new model for nuclear envelope breakdown. Molecular biology of the cell. 2001;12(2):503–10. doi:10.1091/mbc.12.2.503.

25. Beaudouin J, Gerlich D, Daigle N, Eils R, Ellenberg J. Nuclear Envelope Breakdown Proceeds by Microtubule-Induced Tearing of the Lamina. Cell. 2002;108(1):83–96. Publisher: Elsevier. doi:10.1016/S0092-8674(01)00627-4.

26. Lindqvist A, van Zon W, Karlsson Rosenthal C, Wolthuis RMF. Cyclin B1–Cdk1 activation continues after centrosome separation to control mitotic progression. PLoS biology. 2007;5(5):e123. doi:10.1371/journal.pbio.0050123.

27. Gavet O, Pines J. Progressive Activation of CyclinB1-Cdk1 Coordinates Entry to Mitosis. Developmental Cell. 2010;18(4):533–543. doi:10.1016/j.devcel.2010.02.013.

28. Gavet O, Pines J. Activation of cyclin B1–Cdk1 synchronizes events in the nucleus and the cytoplasm at mitosis. Journal of Cell Biology. 2010;189(2):247–59. doi:10.1083/jcb.200909144.

29. Maryu G, Yang Q. Nuclear-cytoplasmic compartmentalization of cyclin B1-Cdk1 promotes robust timing of mitotic events. Cell Reports. 2022;41(13):111870. doi:10.1016/j.celrep.2022.111870.

30. Kapadia N, Nurse P. Spatiotemporal orchestration of mitosis by cyclin-dependent kinase. Nature. 2025;643(8074):1391–9. doi:10.1038/s41586-025-09172-y.

31. Piñeros L, Frolov N, Ruiz-Reynés D, Van Eynde A, Cavin-Meza G, Heald R, et al. The nuclear-cytoplasmic ratio controls the cell-cycle period in compartmentalized frog egg extract. Current Biology. 2025;35(18):4426–4441.e6. Publisher: Elsevier. doi:10.1016/j.cub.2025.07.075.

32. Rombouts J, Gelens L. Dynamic bistable switches enhance robustness and accuracy of cell cycle transitions. PLoS computational biology. 2021;17(1):e1008231. doi:10.1371/journal.pcbi.1008231.

33. Afanzar O, Buss GK, Stearns T, Ferrell J James E. The nucleus serves as the pacemaker for the cell cycle. eLife. 2020;9:e59989. doi:10.7554/eLife.59989.

34. Puls O, Ruiz-Reynés D, Tavella F, Jin M, Kim Y, Gelens L, et al. Spatial heterogeneity accelerates phase-to-trigger wave transitions in frog egg extracts. Nature Communications. 2024;15(1):10455. doi:10.1038/s41467-024-54752-7.

35. Kim S, Elbaum M. A simple kinetic model with explicit predictions for nuclear transport. Biophysical journal. 2013;105(3):565–9. doi:10.1016/j.bpj.2013.04.025.

36. Rollin R, Joanny JF, Sens P. Physical basis of the cell size scaling laws. Elife. 2023;12:e82490. doi:10.7554/elife.82490.

37. Chae SJ, Kim DW, Lee S, Kim JK. Spatially coordinated collective phosphorylation filters spatiotemporal noises for precise circadian timekeeping. iScience. 2023;26(4):106554. doi:10.1016/j.isci.2023.106554.

38. Shindo Y, Amodeo AA. Modeling the role for nuclear import dynamics in the early embryonic cell cycle. Biophysical Journal. 2021;120(19):4277–86. doi:10.1016/j.bpj.2021.05.005.

39. Novak B, Pataki Z, Ciliberto A, Tyson JJ. Mathematical model of the cell division cycle of fission yeast. Chaos: An Interdisciplinary Journal of Nonlinear Science. 2001;11(1):277–86. doi:10.1063/1.1345725.

40. Tyson JJ, Csikasz-Nagy A, Novak B. The dynamics of cell cycle regulation. BioEssays. 2002;24(12):1095–109. doi:10.1002/bies.10191.

41. Govaerts W, Sonck C. Computational study of a budding yeast model of Tyson and Novák. Mathematics and Computers in Simulation. 2014;96:207–23. Differential and Integral Equations with Applications in Biology and Medicine. doi:10.1016/j.matcom.2013.01.007.

42. Calzone L, Thieffry D, Tyson JJ, Novak B. Dynamical modeling of syncytial mitotic cycles in Drosophila embryos. Molecular Systems Biology. 2007;3(1):MSB4100171. doi:10.1038/msb4100171.

43. Parra-Rivas P, Ruiz-Reynés D, Gelens L. Cell cycle oscillations driven by two interlinked bistable switches. Molecular Biology of the Cell. 2023;34(6):ar56. doi:10.1091/mbc.e22-11-0527.

44. Sha W, Moore J, Chen K, Lassaletta AD, Yi CS, Tyson JJ, et al. Hysteresis drives cell-cycle transitions in Xenopus laevis egg extracts. Proceedings of the National Academy of Sciences. 2002;100(3):975–980. doi:10.1073/pnas.0235349100.

45. Mochida S, Rata S, Hino H, Nagai T, Novák B. Two Bistable Switches Govern M Phase Entry. Current Biology. 2016;26(24):3361–7. doi:10.1016/j.cub.2016.10.022.

46. Rata S, Suarez Peredo Rodriguez MF, Joseph S, Peter N, Echegaray Iturra F, Yang F, et al. Two Interlinked Bistable Switches Govern Mitotic Control in Mammalian Cells. Current Biology. 2018;28(23):3824–32.e6. doi:10.1016/j.cub.2018.09.059.

47. Kamenz J, Gelens L, Ferrell JE. Bistable, Biphasic Regulation of PP2A-B55 Accounts for the Dynamics of Mitotic Substrate Phosphorylation. Current Biology. 2021;31(4):794–808.e6. doi:10.1016/j.cub.2020.11.058.

48. Tsai TYC, Theriot JA, Ferrell JE. Changes in Oscillatory Dynamics in the Cell Cycle of Early Xenopus laevis Embryos. PLoS Biology. 2014;12(2):e1001788. doi:10.1371/journal.pbio.1001788.

49. Milo R, Phillips R. Cell biology by the numbers. Garland Science; 2015. doi:10.1201/9780429258770.

50. Kumar M, Mommer MS, Sourjik V. Mobility of cytoplasmic, membrane, and DNA-binding proteins in Escherichia coli. Biophysical journal. 2010;98(4):552–9. doi:10.1016/j.bpj.2009.11.002.

51. Levy DL, Heald R. Nuclear size is regulated by importin α and Ntf2 in Xenopus. Cell. 2010;143(2):288–98. doi:10.1016/j.cell.2010.09.012.

52. Levy DL, Heald R. Mechanisms of Intracellular Scaling. Annual Review of Cell and Developmental Biology. 2012;28(1):113–35. PMID: 22804576. doi:10.1146/annurev-cellbio-092910-154158.

53. Chang JB, Ferrell Jr JE. Mitotic trigger waves and the spatial coordination of the Xenopus cell cycle. Nature. 2013;500(7464):603–607. doi:10.1038/nature12321.

54. Rombouts J, Vandervelde A, Gelens L. Delay models for the early embryonic cell cycle oscillator. PLOS ONE. 2018;13(3):e0194769. doi:10.1371/journal.pone.0194769.

55. Eibauer M, Pellanda M, Turgay Y, Dubrovsky A, Wild A, Medalia O. Structure and gating of the nuclear pore complex. Nature communications. 2015;6(1):7532. doi:10.1038/ncomms8532.

